# Proteomic characterization of *Schyzocotyle acheilognathi* exosomes and prediction of their potential host-interaction functions

**DOI:** 10.64898/2026.12.04.771303

**Authors:** Yuying Shi, Dong Zhang, Ivan Jakovlic, Yiwen Ma

## Abstract

Exosomes are nanoscale membrane-bound vesicles secreted by cells into the extracellular environment, and parasite-derived exosomes play a pivotal role in host-parasite interactions by delivering functional proteins and regulatory molecules to host cells. *Schyzocotyle acheilognathi* is a widely distributed, invasive intestinal tapeworm of freshwater fish. However, the protein composition and potential host-interaction functions of its exosomes remain poorly understood. Here, we isolated and characterized exosomes from the culture supernatant of in vitro-maintained *S. acheilognathi*, and profiled their protein cargo using LC-MS/MS-based proteomics combined with Gene Ontology (GO) and Kyoto Encyclopedia of Genes and Genomes (KEGG) functional enrichment analyses. The isolated vesicles exhibited typical exosomal characteristics, and deduplication yielded 877 non-redundant proteins. Functional enrichment analyses revealed that these proteins were significantly enriched in processes such as multivesicular body organization and endosomal transport, ubiquitination and proteasomal homeostasis, endocytosis, and regulation of the actin cytoskeleton, as well as immune-related pathways including regulation of NF-κB activity, cytokine-mediated signaling, Toll-like receptor signaling, TGF-β receptor signaling, and FcγR-mediated phagocytosis. Together, these findings delineate the proteomic cargo and putative functional repertoire of *S. acheilognathi* exosomes, providing foundational data for identifying candidate parasite-host effector molecules and potential anthelmintic targets.

## Introduction

Aquaculture plays a vital role in ensuring global food security^[1, 2]^. However, parasitic diseases remain a key factor restricting the health and growth of farmed fish, particularly during the hatching and juvenile stages, often causing significant losses and imposing a heavy economic burden on global aquaculture^[3-5]^. Among these pathogens, parasitic flatworms (Neodermata) represent a major group threatening farmed fish and the sustainable development of the industry^[6,7]^.

*Schyzocotyle acheilognathi* (formerly *Bothriocephalus acheilognathi*), belonging to the phylum Platyhelminthes and class Cestoda, is one of the most widely distributed and destructive invasive parasites in freshwater ecosystems^[8, 9]^. The tapeworm attaches to the anterior intestine of its host via bothria on its heart-shaped scolex and absorbs nutrients directly across its tegumental microtriches. Infection causes intestinal mucosal damage, inflammation, and malnutrition, while heavy worm burdens can lead to physical tangling, intestinal obstruction, and even host mortality^[5, 10-13]^. Unlike most cestodes, which utilize endothermic mammals as definitive hosts, *S. acheilognathi* primarily infects ectothermic aquatic hosts such as fish^[8, 9]^. It has a simple life cycle and an exceptionally broad host range -- having been reported in 312 fish species across 14 orders and 38 families, as well as 11 non-fish hosts worldwide (excluding Antarctica)^[9]^. Its outbreaks are particularly common in intensive farming systems of cyprinids such as common carp and grass carp^[9, 11, 14]^. Currently, control measures rely heavily on chemotherapeutics such as praziquantel, niclosamide, mebendazole, and fenbendazole^[14-17]^. However, their application is constrained by a lack of ovicidal activity, high rates of reinfection, emerging drug resistance, and environmental and food-safety concerns^[18-20]^. Therefore, elucidating the molecular mechanisms underlying parasite-host interactions and identifying novel intervention targets are urgently needed.

Extracellular vesicles (EVs) are membrane-bound vesicles released by cells that carry bioactive cargo, including proteins, nucleic acids, lipids, and metabolites, playing a central role in intercellular signaling and immunomodulation between parasites and their hosts^[21, 22]^. In particular, exosomes (approximately 30-150 nm in diameter) are critical for the colonization and host manipulation of parasitic flatworms^[21, 23]^. The exosomal proteome comprises conserved biogenesis and structural components -- such as Alix, TSG101, and tetraspanins (CD9, CD63, and CD81)^[21, 24, 25]^ -- as well as an array of effector molecules involved in immune evasion, protease inhibition, and host regulation^[26-28]^. For instance, heat shock proteins, serine protease inhibitors, cathepsins, and thioredoxins identified in exosomes from helminths such as *Fasciola hepatica, Trichuris spp*., *Schistosoma mansoni*, and *Echinococcus multilocularis* have been shown to mediate parasite-host interactions^[26, 29-31]^.

Nevertheless, existing helminth exosome studies have largely focused on parasites of mammalian hosts^[25, 26, 32]^. To our knowledge, no systematic proteomic studies have yet been reported for exosomes from parasitic flatworms infecting ectothermic hosts such as fish, leaving the protein composition and potential interactive functions of *S. acheilognathi* exosomes uncharacterized. To address this knowledge gap, we established protocols for the in vitro culture of *S. acheilognathi* and the isolation and characterization of its exosomes. Using LC-MS/MS-based proteomics integrated with Gene Ontology (GO) and Kyoto Encyclopedia of Genes and Genomes (KEGG) functional enrichment analyses, we systematically delineated the proteomic cargo of *S. acheilognathi* exosomes and screened candidate proteins potentially involved in host interactions, providing foundational data for elucidating the pathogenic and immunomodulatory mechanisms of this tapeworm.

## 2 Materials and Methods

### 2.1 Sample Collection

Infected juvenile grass carp (*Ctenopharyngodon idella*; body length = 8-10 cm) were collected from Shanglian Fish Farm (112.84°E, 27.85°N), a commercial aquaculture farm in Xiangtan, Hunan Province, China. The fish were anesthetized with MS-222, euthanized by decapitation, and immediately dissected. *S. acheilognathi* tapeworms were isolated from the intestine and washed three times with 0.65% physiological saline to remove residual host tissues and intestinal contents from the parasite surface.

### 2.2 Ethics Statement

All animal experiments in this study were approved by the Ethics Committee of the College of Ecology, Lanzhou University (Approval: EAF2024010). All experimental procedures were performed in accordance with relevant institutional and national guidelines for the care and use of laboratory animals and are reported in compliance with the ARRIVE guidelines.

### 2.3 Culture Medium Collection

In a biosafety cabinet, the isolated tapeworms were washed three additional times with physiological saline containing a triple-antibiotic solution (penicillin, streptomycin, and an antimycotic agent) to remove surface debris and suppress microbial contamination. The cleaned worms were randomly assigned to three groups (serving as three independent biological replicates) and transferred into 12-well plates at one worm per well to prevent physical tangling. The culture medium was prepared by mixing 65% physiological saline, RPMI-1640 medium, and triple-antibiotic solution at a volume ratio of 1:1:0.02. To mimic the hypoxic and dark environment of the grass carp intestine, the wells were sealed with Parafilm, and the plates were wrapped in aluminum foil and maintained at room temperature. Every 12 h, the worms were washed with antibiotic-containing physiological saline in a biosafety cabinet and transferred to fresh medium, while the spent medium was collected and stored at −80°C. The supernatant from the first 12 h was discarded to minimize interference from residual host proteins. Depending on worm viability, conditioned medium was collected continuously for 10 days for subsequent experiments.

### 2.4 Exosome Isolation and Purification

The collected culture medium was sequentially centrifuged at 500 × *g* for 10 min, 2,000 × g for 10 min, and 14,000 × g for 30 min, and the supernatant was retained at each step to remove parasite eggs and cellular debris. The resulting supernatant was passed through a 0.22-μm sterile filter, and the filtrate was concentrated to approximately 240 μL using 10-kDa molecular weight cutoff (MWCO) ultrafiltration centrifugal tubes at 3,500 rpm. Subsequently, the concentrate was subjected to ultracentrifugation at 100,000 × *g* for 2 h to pellet the exosomes. After discarding the supernatant, the pellet was resuspended in sterile PBS and ultracentrifuged again at 100,000 × *g* for 2 h to minimize contamination from residual medium components and soluble proteins. The final exosome pellets from the three biological replicates were each resuspended in 240 μL of sterile PBS. All exosome isolation and purification procedures were performed at 4°C. Protein concentrations were determined using a BCA assay to verify that the samples met the requirements for downstream characterization and proteomic analysis.

### 2.5 Transmission Electron Microscopy (TEM)

A 10-μL aliquot of the exosome suspension was placed onto a piece of Parafilm, and a copper grid was floated face-down on the droplet for 15 min for adsorption. The grid was then transferred face-down onto a 10-μL droplet of 2% paraformaldehyde for 20 min for fixation, followed by negative staining on a 10-μL droplet of 2% phosphotungstic acid for 90 s. Excess liquid was gently blotted away with filter paper, and the grid was air-dried in the dark at room temperature for 30 min before observation and imaging under a transmission electron microscope.

### 2.6 Nanoparticle Tracking Analysis (NTA)

The sample chamber was flushed with PBS using a syringe, and the nanoparticle tracking analyzer and its accompanying software were initialized for self-calibration. To verify instrument performance, 1 μL of calibration standard was mixed into 2 mL of PBS and measured for particle size. Subsequently, each exosome sample was diluted 1,200-fold in PBS to a final volume of 2 mL and injected into the sample chamber using a 1-mL syringe for particle size distribution and concentration measurements, after which the analysis reports were exported.

### 2.7 Western Blot Analysis

Aliquots of 8 μg of exosomal protein were mixed with 5× SDS-PAGE loading buffer, denatured by heating at 100°C for 10 min, separated by 12% SDS-PAGE, and electrotransferred onto PVDF membranes at 200 mA for 50 min in an ice bath. Membranes were blocked with 5% non-fat milk in TBST at room temperature for 1 h and incubated overnight at 4°C with primary antibodies: rabbit anti-HSP70 (1:5,000) and mouse anti-14-3-3 (1:1,000). After washing with TBST, the membranes were incubated with the corresponding HRP-conjugated goat anti-rabbit or goat anti-mouse IgG secondary antibodies (1:2,000) at room temperature for 1 h. Following thorough washing with TBST, protein bands were visualized using enhanced chemiluminescence (ECL) reagents and imaged with a chemiluminescence imaging system, with HSP70 and 14-3-3 serving as exosomal markers.

### 2.8 LC–MS/MS Analysis

Following sample pretreatment and trypsin digestion, exosomal peptides were analyzed by LC-MS/MS using an UltiMate 3000 RSLCnano liquid chromatography system coupled to a Q Exactive HF mass spectrometer. Peptides were separated on a C18 trap column and a self-packed analytical column using mobile phase A (97% ultrapure water, 0.1% formic acid, and 3% DMSO) and mobile phase B (97% acetonitrile, 0.1% formic acid, and 3% DMSO) at a flow rate of 300 nL/min under a linear gradient. Both MS1 and MS2 spectra were acquired in data-dependent acquisition (DDA) mode.

### 2.9 Proteomic Data Analysis

Raw LC-MS/MS data were searched using MaxQuant (v2.6.7.0)^[33]^ with its built-in Andromeda search engine against a concatenated database comprising the predicted *S. acheilognathi* proteome and the grass carp reference proteome (GCF_019924925.1)^[34]^, with the latter included to identify and exclude host-derived contaminants.

Trypsin/P was specified as the digestion enzyme with a maximum of two missed cleavages allowed. Carbamidomethylation of cysteine was set as a fixed modification, while methionine oxidation, protein N-terminal acetylation, and asparagine/glutamine deamidation were set as variable modifications. Precursor ion mass tolerances were set to 20 ppm for the first search and 4.5 ppm for the main search, and the fragment ion mass tolerance was set to 20 ppm. Proteins that could not be distinguished based on unique peptides alone were grouped into a single protein group, and the false discovery rate (FDR) was controlled at 1% at both the peptide and protein levels. The MaxQuant output file (proteinGroups.txt) was filtered and processed in Perseus (v2.1.5.0)^[35]^: entries marked as “Reverse,” “Potential contaminant,” or “Only identified by site,” as well as grass carp-derived proteins, were removed. Only *S. acheilognathi* proteins supported by at least two unique peptides were retained, and intensity-based absolute quantification (iBAQ) values calculated by MaxQuant were extracted to evaluate relative protein abundance.

Deduplicated protein IDs shared across all three biological replicates were defined as the target set, and model IDs with corresponding functional annotations in the predicted *S. acheilognathi* proteome served as the background set. Gene Ontology (GO; biological process, cellular component, and molecular function) and Kyoto Encyclopedia of Genes and Genomes (KEGG) pathway annotations were extracted from eggNOG-mapper (v2.1.13)^[36]^ outputs, and functional enrichment analyses were performed with an adjusted *P* < 0.05 as the significance threshold.

## 3 Results

### 3.1 Morphological and Molecular Characterization of S. acheilognathi Exosomes

TEM revealed abundant round or oval bilayer-membrane vesicles of varying sizes with distinct borders and intact structures, exhibiting the typical saucer-like (cup-shaped) morphology of exosomes. NTA indicated a continuous particle size distribution with a main peak within the typical exosomal size range; small membrane-bound vesicles accounted for the majority of the population, accompanied by a minor proportion of larger vesicular particles. Western blot analysis demonstrated clear, specific immunoreactive bands for the conserved exosomal markers HSP70 and 14-3-3.

**Figure 1.**
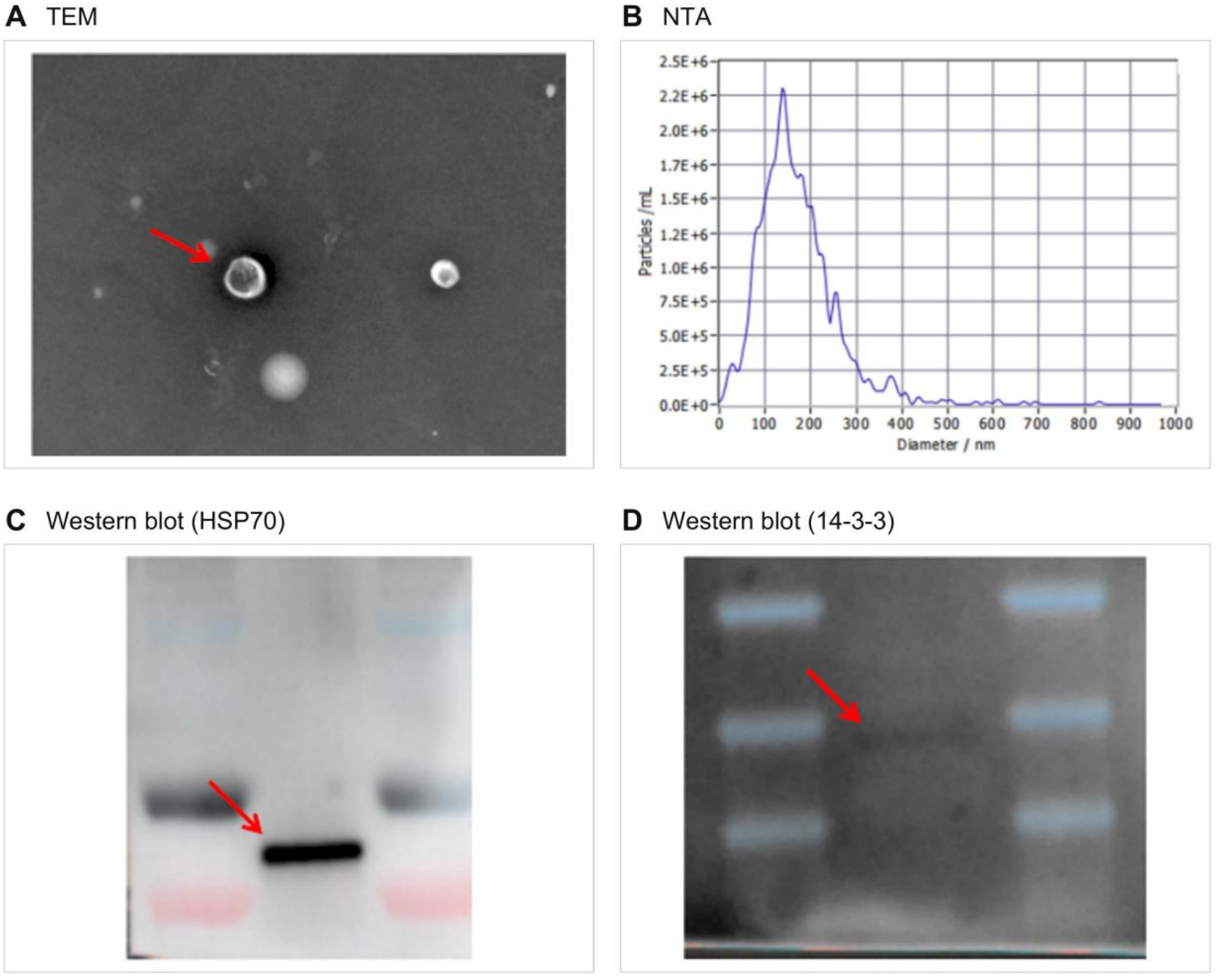
Morphological, particle size, and marker protein characterization of *S. acheilognathi* exosomes. (A) TEM observation of *S. acheilognathi* exosomes; red arrowheads indicate typical saucer-like (cup-shaped) bilayer-membrane vesicles. (B) Particle size distribution and particle concentration of exosomes measured by NTA. (C) Western blot detection of the conserved exosomal marker HSP70; the red arrowhead indicates the specific immunoreactive band (flanked by protein molecular weight markers). (D) Western blot detection of the conserved exosomal marker 14-3-3; the red arrowhead indicates the specific immunoreactive band.

### 3.2 Proteomic Analysis of S. acheilognathi Exosomes

Based on LC-MS/MS identification, deduplication by protein ID yielded 877 non-redundant proteins from *S. acheilognathi* exosomes, of which 715 received eggNOG functional annotations.

Using a Benjamini-Hochberg-adjusted *P*<0.05 as the significance threshold, Gene Ontology (GO) enrichment analysis identified 884 significantly enriched terms. Representative terms in the biological process (BP) category included multivesicular body organization and endosomal transport, as well as immune response-regulating signaling pathway, cytokine-mediated signaling pathway, and positive regulation of NF-κB transcription factor activity. Among ubiquitin-related terms, ubiquitin-dependent protein catabolic process via the multivesicular body sorting pathway (adjusted *P* = 1.09 × 10^−7^), regulation of protein monoubiquitination (adjusted *P* = 2.10 × 10^−5^), and protein deubiquitination (adjusted *P* = 0.00177) were significantly enriched. Within the cellular component (CC) category, vesicle lumen, endosome membrane, ESCRT complex, extracellular exosome, and proteasome complex were significantly enriched. In the molecular function (MF) category, representative enriched terms included GTP binding, ubiquitin binding, and ubiquitin-specific protease binding.

Kyoto Encyclopedia of Genes and Genomes (KEGG) pathway analysis identified 83 significantly enriched pathways. Endocytosis (adjusted *P* = 1.91 × 10^−25^) and regulation of actin cytoskeleton (adjusted *P* = 2.14 × 10^−6^) were significantly enriched. Immune-related pathways included FcγR-mediated phagocytosis (adjusted *P* = 4.72 × 10^−9^), phagosome (adjusted *P* = 0.00252), and Toll-like receptor signaling pathway (adjusted *P* = 0.0111). The proteasome pathway was also significantly enriched (adjusted *P* = 0.00252), which, together with the enrichment of GO terms related to ubiquitin binding, deubiquitination, and protein degradation, points to roles in protein homeostasis. These enrichment results describe the functional annotation profile of the exosomal protein repertoire, whereas their specific effects on host immune signaling require further experimental validation.

**Figure 2.**
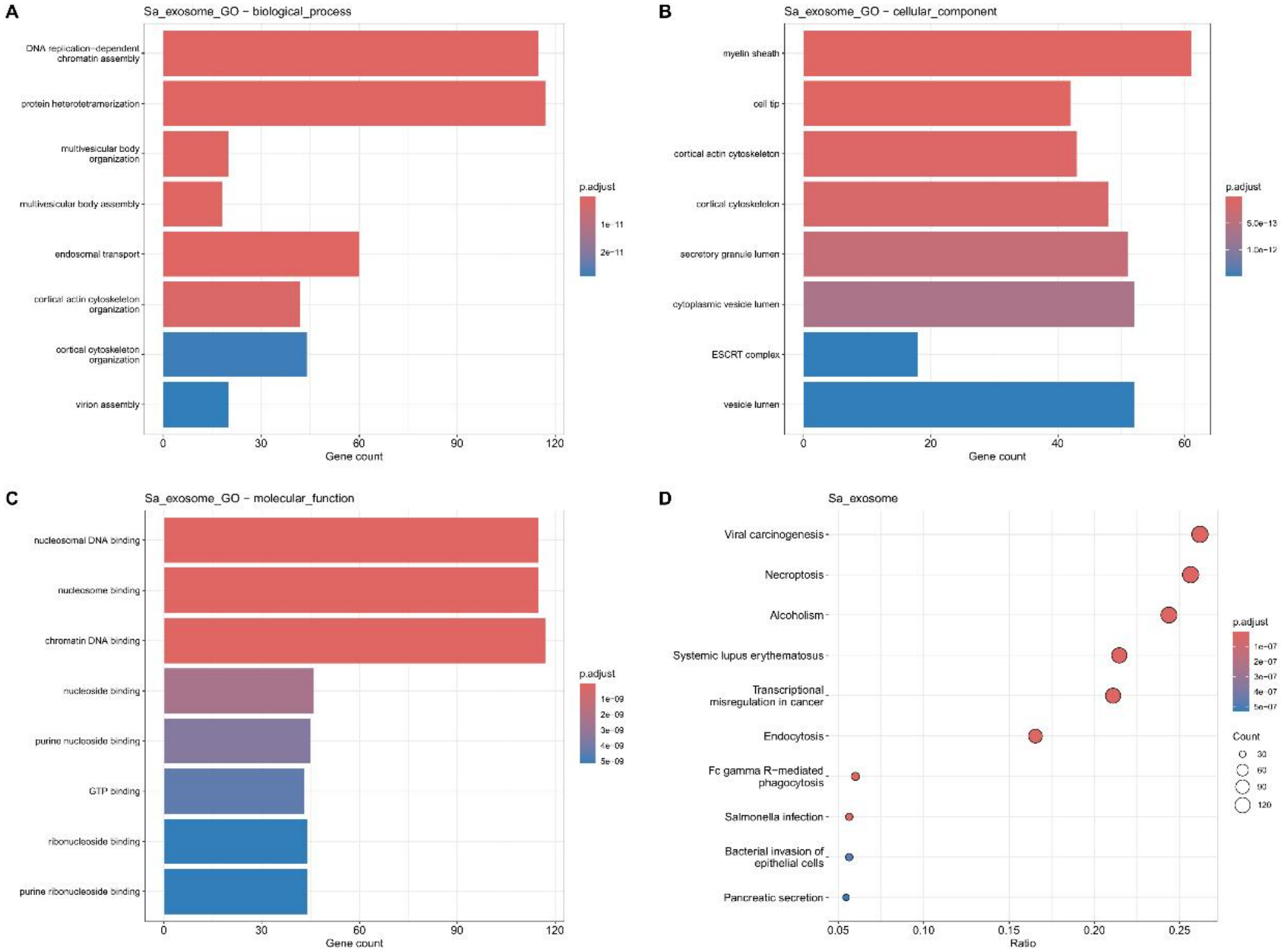
Gene Ontology (GO) and Kyoto Encyclopedia of Genes and Genomes (KEGG) functional enrichment analyses of *S. acheilognathi* exosomal proteins. (A–C) Bar plots of GO enrichment analysis for *S. acheilognathi* 877 exosomal proteins across biological process (BP, A), cellular component (CC, B), and molecular function (MF, C); the horizontal axis represents the enriched protein/gene count (Gene count), and the color gradient indicates the adjusted significance level (p.adjust). (D) Bubble plot of KEGG pathway enrichment analysis; the horizontal axis represents the enrichment ratio (Ratio), bubble size indicates the number of enriched proteins/genes (Count), and the color gradient represents the adjusted significance level (p.adjust).

## 4 Discussion

Exosomes serve as important vehicles through which parasitic helminths deliver bioactive molecules to their hosts, playing pivotal roles in parasite colonization, tissue interaction, and immunomodulation^[22, 28, 29]^. In this study, we established an isolation and characterization workflow for *S. acheilognathi* exosomes and systematically profiled their proteomic cargo. Morphological observation, particle size distribution, and marker protein detection corroborated one another, confirming that the isolated vesicles possessed typical exosomal characteristics.

In terms of composition, *S. acheilognathi* exosome-like vesicles contained both evolutionarily conserved helminth proteins, such as HSP70 and 14-3-3, and a substantial repertoire of species-specific proteins, closely mirroring the general proteomic profiles reported for exosomes from *Fasciola hepatica, Schistosoma mansoni*, and *Taenia asiatica*^[26, 30, 37]^. Among these components, conserved molecules such as heat shock proteins and 14-3-3 proteins may contribute to protein homeostasis and signal transduction^[38, 39]^, respectively, whereas species-specific proteins may be associated with adaptation to the piscine intestinal microenvironment and modulation of host interactions^[11]^.

Functional enrichment analysis suggests that these exosomal proteins may participate in host immunomodulation and remodeling of the intestinal mucosal microenvironment. Enriched GO terms encompassed immune-related processes such as regulation of NF-κB activity, cytokine-mediated signaling, TRIF-dependent Toll-like receptor signaling, and TGF-β receptor signaling, while KEGG analysis also revealed enrichment of metabolic and immune-associated pathways, including the PPAR signaling pathway. Given the central roles of NF-κB, TLR, and TGF-β pathways in inflammatory initiation, immune homeostasis, and tissue repair, helminth exosomes may modulate host immune responses and the local microenvironment across multiple dimensions to facilitate long-term colonization in the grass carp anterior intestine, consistent with immunomodulatory roles reported for exosomes from Schistosoma and Echinococcus species^[28, 31, 40]^.

Furthermore, the enrichment of ABC transporters, endocytosis, and cytoskeleton remodeling, together with molecular functions such as protease binding and phosphatidylserine binding, suggests that these exosome-like vesicles may be involved in transmembrane substrate transport, vesicle uptake, and membrane-interface interactions^[41, 42]^. In particular, the enrichment of ABC transporters may be potentially linked to substrate transport, xenobiotic efflux, and variations in drug susceptibility^[43, 44]^, although this remains to be experimentally verified. Based on these findings, proteolytic enzymes, antioxidant and detoxification-related proteins, tetraspanins, molecular chaperones, and ABC transporters represent priority candidate effector molecules for future studies aimed at identifying novel anthelmintic intervention targets^[26, 30]^.

Nevertheless, certain limitations of this study should be acknowledged. Our current conclusions rely primarily on proteomic profiling and bioinformatic predictions, and the direct physical interactions and functional effects of candidate molecules on host targets remain to be experimentally validated. Future work will integrate in vitro functional assays with in vivo infection models to elucidate the mechanisms of action of key candidate proteins.

## Data Availability Statement

The raw mass spectrometry proteomics data generated in this study will be deposited to the ProteomeXchange Consortium via the iProX partner repository and will be made publicly available upon publication. All other data supporting the findings of this study are included within the article and its supplementary materials.

